# An IFI27-Mitochondrial Axis Promotes Extravillous Trophoblast Development During Human Placentation

**DOI:** 10.64898/2026.12.09.772768

**Authors:** Purbasa Dasgupta, Rajnish Kumar, Soma Ray, Asef Jawad Niloy, Daniel Jalilpoor, Soumen Paul

## Abstract

Successful human placentation requires the differentiation of extravillous trophoblasts (EVTs), which invade the maternal decidua and remodel uterine spiral arteries. Defective EVT development is associated with pregnancy complications, including preeclampsia and fetal growth restriction. Although mitochondria are increasingly recognized as important regulators of cellular differentiation, the significance of mitochondrial function and its underlying regulatory mechanisms in human EVT development remain poorly understood. Here, Using human trophoblast stem cell (hTSC)-based differentiation model, we demonstrate that EVT differentiation is associated with enhanced mitochondrial cristae formation and increased mitochondrial respiration, reflecting coordinated remodeling of mitochondrial ultrastructure and enhancement of respiratory capacity to meet the bioenergetic demands of EVT development. We further identify interferon alpha-inducible protein 27 (IFI27), an interferon-stimulated gene product, as a previously unrecognized regulator that actively promotes EVT development by orchestrating mitochondrial structural and functional maturation. IFI27 is selectively induced in EVTs during early human placentation. We demonstrate that IFI27 localizes to mitochondria and is essential for efficient EVT differentiation. Depletion of IFI27 compromises mitochondrial remodeling and impairs the acquisition of the differentiated EVT phenotype. Collectively, our findings reveal the functional importance of mitochondrial adaptation during human EVT development and establish IFI27 as a critical regulator linking mitochondrial architecture and bioenergetics to trophoblast lineage progression. These findings provide mechanistic insights into human placental development and suggest a potential basis for mitochondrial dysfunction-associated pregnancy complications.

## Introduction

Successful human placentation requires the coordinated differentiation of trophoblast progenitors into specialized cell lineages that establish and maintain the maternal–fetal interface. During early pregnancy, CTB progenitors give rise to two major differentiated trophoblast populations: syncytiotrophoblasts (STBs), which mediate maternal–fetal exchange and produce hormones essential for pregnancy maintenance, and EVTs, which invade the maternal decidua and remodel uterine spiral arteries to establish adequate uteroplacental perfusion (Burton and Fowden, 2015; Knofler et al., 2019; Turco and Moffett, 2019). EVT differentiation is a highly coordinated developmental process involving changes in transcriptional programs, cell adhesion, migratory behavior, and extracellular matrix remodeling (Damsky et al., 1994; Lala and Chakraborty, 2003; Zhou et al., 1997). Defective EVT differentiation or invasion can compromise spiral artery remodeling and is associated with pregnancy complications, including preeclampsia, fetal growth restriction, and early pregnancy loss (Brosens et al., 2011; Burton and Jauniaux, 2018; Burton et al., 2019). Despite substantial progress in identifying transcription factors and signaling pathways controlling EVT specification (Kim et al., 2024; Okae et al., 2018; Varberg et al., 2023), the intracellular mechanisms that coordinate EVT maturation with the acquisition of its specialized cellular functions remain incompletely understood.

Mitochondrial function could be an important regulator for cell fate determination (Bahat and Gross, 2019; Chandel, 2014) and emerging evidences implicated importance of mitochondrial function in placental development and trophoblast physiology (Acharya et al., 2026; Jahan et al., 2023; Milano-Foster et al., 2026). Placental mitochondria exhibit distinct structural and metabolic properties that vary among trophoblast populations and across gestation, reflecting the specialized functional requirements of different placental cell types (Acharya et al., 2026; Podinic et al., 2024; Veeneman et al., 2001). Furthermore, mitochondrial dysfunction, characterized by altered respiratory activity, oxidative stress, and disturbances in mitochondrial dynamics, has been implicated in placental disorders, particularly preeclampsia and fetal growth restriction (Bina et al., 2022; Holland et al., 2018; Mando et al., 2014; Voros et al., 2025). However, most of the studies have focused on mitochondrial dysfunction in established placental disease rather than the molecular mechanisms regulating mitochondrial maturation during early trophoblast lineage development. Consequently, whether specific mitochondrial regulatory proteins actively promote the differentiation and maturation of invasive EVTs remains an important unanswered question.

IFI27, also known as ISG12a, is a small interferon-stimulated protein originally characterized in the context of cellular responses to type I interferons (Rasmussen et al., 1993; Schneider et al., 2014; Schoggins et al., 2011). IFI27 belongs to a family of interferon-inducible membrane-associated proteins and has been implicated in the regulation of cell survival, apoptosis, and mitochondrial function (Cui et al., 2023; Jin et al., 2018; Rosebeck and Leaman, 2008). Previous studies demonstrated that IFI27 associates with mitochondrial membranes and can modulate mitochondrial membrane potential, cytochrome c release, and apoptotic sensitivity in a context-dependent manner (Rosebeck and Leaman, 2008). Interestingly, studies in adipocytes have also revealed importance of IFI27 in maintaining mitochondrial activity and supporting cellular differentiation. Depletion of IFI27 in brown and beige adipocytes reduces the expression of mitochondrial tricarboxylic acid cycle enzymes and electron transport chain components and impairs thermogenic differentiation (Cui et al., 2023; Jin et al., 2018). These observations suggest that IFI27 may function beyond its established association with interferon responses and apoptosis, potentially serving as a regulator of mitochondrial activity during specialized cellular differentiation. Nevertheless, the developmental functions of IFI27, particularly in human trophoblast lineages, remain largely unexplored.

In this study, we identify IFI27 as a previously unrecognized regulator of EVT maturation during human placentation. We demonstrate that IFI27 expression is selectively induced during EVT differentiation and that IFI27 is required for efficient acquisition of the mature EVT phenotype. Furthermore, we establish that IFI27 localizes to mitochondria and is necessary for mitochondrial maturation during EVT development. Together, these findings uncover a functional connection between IFI27-dependent mitochondrial maturation and EVT differentiation.

## Materials and Methods

### Human trophoblast stem cells culture

CT27 hTSC line was kindly shared by Dr. Hiroaki Okae (Tohoku University, Japan). The cells were maintained, passaged, and differentiated as reported in (Okae et al., 2018; Ray et al., 2022). The cells were tested for mycoplasma using mycoplasma detection kit (ATCC, 30-1012K). Culture conditions are briefly mentioned below. All associated reagents and their sources to culture hTSCs in stem state and STB/EVT differentiation are mentioned in Supplementary Table 1.

#### hTSC culture proliferative condition

Cells were maintained in hTSC stem-state culture medium comprised of DMEM/F12 supplemented with 0.1mM 2-mercaptoethanol, 0.2% FBS, 0.5% Penicillin-Streptomycin, 0.3% BSA, 1% ITS-X supplement, 1.5μg/ml L-ascorbic acid, 50ng/ml EGF, 2μM CHIR99021, 0.5μM A83-01, 1μM SB431542, 0.8mM VPA and 5μM Y27632. Cells were cultured at 37°C in 5% CO2 and the culture media was replaced every 2 days. When the cells reached 60% to 80% confluence, they were dissociated using TrypLE for 5-7 minutes at 37°C and passaged to a new Collagen IV coated plate.

#### hTSC to EVT differentiation culture condition

For EVT differentiation, hTSCs (1x10^5^ cells in each well of a 6 well tissue culture plate) were seeded in EVT culture medium, composed of DMEM/F12 supplemented with 0.1mM 2-mercaptoethanol, 0.5% Penicillin-Streptomycin, 0.3% BSA, 1% ITS-X supplement, 100 ng/ml NRG1, 7.5 μM A83-01, 2.5μM Y27632 and 4% KnockOut Serum Replacement. To this media matrigel was added to a final concentration of 2% after the cells were resuspended in the media. On day 3 the medium was replaced with EVT medium without NRG1 and the matrigel was added to a final concentration of 0.5%. Cells were cultured in this condition for another 3 days, when most of the cells developed to matured EVTs.

### Transmission Electron microscopy

To visualize mitochondria in hTSCs using Transmission electron microscopy (TEM) we followed earlier described protocol. Briefly, cells were cultured in gelatin-coated coverglass and fixed with 2.5% glutaraldehyde in PBS, PH7.4 for 1 hr at room temperature. Samples were washed 3 times with PBS at room temperature and post-fixed for 1hr at 4^0^C in 1% osmium tetroxide with 1% potassium ferricyanide. Afterwards samples were dehydrated using graded ethanol series. After this Thompson molds™ slots were filled with complete medium formula of embed 812 resin. Place the mold in 60^0^ C overnight. Sections (80nM) were made using a diamond knife and Leica UC-7. Samples were then imaged in a JEOL JEM-1400 TEM at 80KV transmission electron microscope.

### Oroboros Respirometry Assay

Mitochondrial respiration was measured for hTSC and hTSC-derived EVT cells (1 x 10^6^) using an Oroboros Oxygraph 2000 high-resolution respirometer with a substrate–uncoupler–inhibitor titration protocol. The cells were resuspended in ∼200 µL of MiR05 buffer (0.5 mM EGTA, 3mM MgCl2, 60 mM KMES, 20 mM glucose, 10 mM KH_2_PO_4_, 20 mM HEPES, 110 mM sucrose, 0.1% BSA, pH 7.1). With 5µg/mL digitonin, cells were vortexed and then added to Oroboros chamber (100 µL per chamber). On achieving a stable signal, 10 mM pyruvate + 5 mM malate was added to the chamber. Next, 4 mM of ADP was added to the chamber and waited for stable signal. Next, 10 mM succinate was added. Lastly, FCCP was titrated. The chamber were maintained at 37°C with stirring 750 rpm. The readings were normalized with amount of protein concentrations and number of cells.

### Measuring ATP/ADP Ratio

ATP/ADP ratio was measured for hTSC and during hTSC to EVT differentiation using s ATP/ADP Ratio Chemiluminescence Assay kit (ThermoFisher Scientific #EEA084) following manufacturers protocol. This assay quantitatively measures ATP before and after enzymatic conversion of ADP to ATP, allowing accurate determination of the ATP/ADP ratio. Luminescent signals were detected using a SpectraMax® M5 luminescence microplate reader.

### Quantitation of mtDNA copy number

A Human Mitochondrial DNA Monitoring kit (Takara Bio, #7246) was used to quantify mtDNA copy number. The kit is designed to quantify the relative number of copies of human mitochondrial DNA (mtDNA) by real-time PCR, using nuclear DNA (nDNA) content as a standard. The kit contains primer pairs for the amplification of four regions: two primer pairs for the detection of mtDNA genes *ND1* and *ND5* and two primer pairs for the detection of nDNA genes *SLCO2B1* and *SERPINA1*. Relative quantification of mtDNA is determined from the difference in Ct values for mtDNA and nDNA.

### Human placental tissues

First-trimester [5(+4) weeks–9(+2) weeks of gestation] human placental tissue sections were obtained from the service of Research Centre for Women’s and Infants’ Health (RCWIH) BioBank at Mount Sinai Hospital, Toronto, Ontario, Canada. All work with human placental tissues were performed after obtaining approval from the University of Kansas Medical Center and the Mount Sinai Hospital human research ethics review committees. All placental tissues were de-identified.

### RNA FISH

*IFI27* transcripts were tested using Paraffin-embedded first-trimester human placental tissues. Transcripts were detected by in situ hybridization using RNAscope Multiplex Fluorescent V2 Assay (323100, Advanced Cell Diagnostics, USA) according to the manufacturer’s instructions. Probe for *IFI27* was obtained from Advanced Cell Diagnostics (44011, NM_0011300800.2, targeting nucleotides 25-541). Probes were used at 50 nM concentrations and incubated for 2 h at 40°C. Fluorescent images were captured on a Nikon Eclipse 90i Upright Fluorescence microscope, USA.

### Single-Cell RNA Sequencing and Analysis

Details of scRNA-seq analyses with first-trimester placenta was performed and reported earlier (Saha et al., 2020). Briefly, single-cell suspensions from two first-trimester placentae were generated and transcriptomic profiles were obtained using the 10x Genomics Chromium Single Cell Gene Expression Solution (10xgenomics.com). The 10x Genomics Loupe Cell Browser software was used to find significant genes, cell types, and substructure within the single-cell data. Raw data for scRNA-Seq in human first-trimester placentae are submitted with GEO accession number GSE145036. scRNA-seq data for early human embryonic development were obtained from the publicly available integrated human embryonic reference dataset generated by the Petropoulos and Lanner laboratories (Zhao et al., 2025) (https://petropoulos-lanner-labs.clintec.ki.se/). This reference atlas integrates six independently published scRNA-seq datasets encompassing preimplantation and postimplantation human embryonic development through gastrulation.

### Lentiviral shRNA–mediated IFI27 knockdown

Lentiviral-mediated knockdown of IFI27 in hTSCs was performed using a short hairpin RNA (shRNA) targeting *IFI27* (target sequence: CTCCGGATTGACCAAGTTCAT; TRCN0000115860, Sigma, Aldrich). A scrambled shRNA construct (Addgene #1864; sequence: CCTAAGGTTAAGTCGCCCTCGC) was used as a control. Lentiviral particles were generated by transfecting the shRNA plasmids into HEK293T packaging cells using standard lentiviral production protocols. Viral supernatants were collected and concentrated using Lenti-X Concentrator (Takara Bio, 631231) according to the manufacturer’s instructions. hTSCs were transduced with concentrated lentiviral particles. Following transduction, cells were selected with puromycin (1µg/mL; Sigma-Aldrich, P8833). After selection, transduced hTSCs were passaged and subsequently maintained in medium containing puromycin. The same selection strategy was applied to control CT27 hTSCs transduced with the scrambled shRNA construct. IFI27 knockdown efficiency was verified by downstream analyses prior to use in subsequent experiments.

### RNA isolation and RT-qPCR

RNA was extracted using the RNeasy Mini Kit (Qiagen, 74104) according to the manufacturer’s instructions. RNA concentration and purity were assessed using a NanoDrop spectrophotometer (Invitrogen). For cDNA synthesis, 1 µg of total RNA was reverse-transcribed using random hexamer primers (Thermo Scientific, S0142) and reverse transcriptase (Invitrogen, 28025-013) following standard protocols. Quantitative real-time PCR was performed using SYBR Green Master Mix (Applied Biosystems, 4367659), with 18S rRNA used as an internal control for normalization. Data analysis and visualization were conducted using GraphPad Prism. Statistical significance was determined using a two-tailed unpaired Student’s t-test. Primer sequences used for RT-qPCR are listed below.

### Primers Used for RT-Qpcr

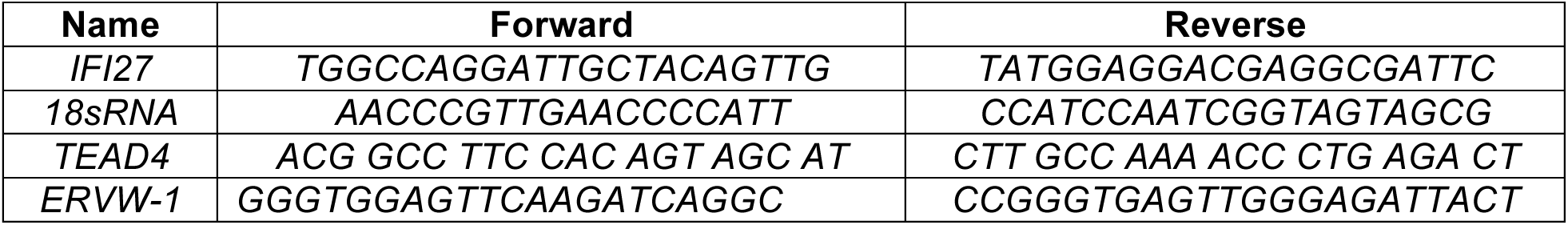

### RNA-Seq analyses

RNA-seq analysis was performed according to published protocol(Ray et al., 2022). Control (expressing the scrambled shRNA) and IFI27-depleted hTSCs (IFI27_Low_hTSCs) were cultured in EVT culture condition and after two days total RNA were isolated using RNeasy Mini Kit following manufacturer’s protocol. Integrity of the total RNA samples was evaluated using an Agilent Technologies 2100 Bioanalyzer. The total RNA fraction was processed by oligo dT bead capture of mRNA, fragmentation, and reverse transcription into cDNA. After ligation with the appropriate Unique Dual Index (UDI) adaptors, the cDNA library was prepared using the Universal Plus mRNA-seq +UDI library preparation kit (NuGEN#0508-08)). Adaptor and low-quality reads were removed using Rfastp R package. Reads were mapped to reference genome hg38 using Rsubread mapping tool. Mapping of reads were done using featureCount tool of subread package. The downstream analysis was done using DEseq2 tool. The raw data for RNA-seq analyses have been submitted to the GEO database with accession No. GSE356580.

### Protein isolation and western blot

Whole-cell lysates were prepared using RIPA buffer (Thermo Scientific, P189900), followed by sonication and protein quantification using the BCA assay (Thermo Scientific, 23227). Equal amounts of protein were denatured in 4× Laemmli buffer (Bio-Rad, 1610747) and resolved by SDS–PAGE at 80–100 V. Proteins were transferred onto Immobilon-P PVDF membranes (Thermo Scientific, 88518) at 300 mA for 1 h on ice. Membranes were blocked and incubated overnight at 4 °C with primary antibodies diluted in 5% skim milk in PBS-T (BD Biosciences, 232100), followed by incubation with appropriate secondary antibodies at room temperature. Protein bands were visualized using enhanced chemiluminescence (ECL) substrate (Sigma, WBLURO500) and imaged with a ChemiDoc system. Anti-IFI27 (Thermo Fisher Scientific, PA5-68038) antibody and Anti-β-Actin antibody (Sigma # A5441) were used.

### Immunofluorescence

Cells were fixed with 4% paraformaldehyde/PBS at 4°C for 10 minutes, permeabilized with PBS-0.25%TritonX at room temperature for 15 minutes and blocked in PBS-0.1%TritonX-10%FBS at room temperature for an hour. Cells were incubated with primary antibodies in PBS-0.1%TritonX-10%FBS at 4°C overnight. On the next day, they were stained with secondary antibody in PBS-0.1%TritonX-10%FBS at room temperature for 2 hours. DAPI (BD Biosciences, 564907) counterstain was done and then antifade mounting media (Invitrogen, S36936) were used. Anti-IFI27 (Thermo Fisher Scientific, PA5-68038), anti-HLA-G (Abcam 7758), and anti-TFAM (Santa Cruz Biotechnology # sc-166965) were used for the study.

### Assessment of mitochondrial membrane potential by TMRE staining

Mitochondrial membrane potential (ΔΨm) was assessed using tetramethylrhodamine ethyl ester (TMRE, Invitrogen#I34261), a membrane potential-sensitive fluorescent dye. Control and IFI27_Low_hTSCs undergoing EVT differentiation were incubated with TMRE (50 nM) at 37°C for 30 min in the dark. Following staining, live cells were imaged by fluorescence microscopy using identical acquisition parameters across experimental groups. Relative TMRE fluorescence intensity was used as an indicator of mitochondrial membrane potential.

### Statistical Analyses

Statistical significance was determined for Oroboros Respirometry Assay, mtDNA quantification and quantitative RT-PCR analyses for mRNA expression. We performed at least n=3 experimental replicates for all these experiments. Independent datasets were analyzed using GraphPad Prism software. For statistical significance of generated data, statistical comparisons between two means were determined with Student’s *t* test, and significantly altered values (*P* ≤ 0.01) are highlighted in the figures by an asterisk RNA-seq data were generated with n = 3 experimental replicates per group. The statistical significance of altered gene expression (absolute fold change ≥1.5 and false discovery rate q-value ≤ 0.05) was initially confirmed with right-tailed Fisher’s exact test.

### Data Availability

Raw data for single cell RNA-Sequencing in human first-trimester placentae are submitted with GEO accession number GSE145036. Bulk RNA-sequencing data in control and IFI27-depleted human trophoblast stem cells have been deposited in the Gene Expression Omnibus under accession number GSE356580.

## Results

### Mitochondrial function is critical for EVT Development

Mitochondrial dysfunction is strongly implicated in placental disorders, including preeclampsia, and is characterized by impaired respiration, increased oxidative stress, and altered mitochondrial dynamics (Bina et al., 2022; Holland et al., 2018; Mando et al., 2014; Voros et al., 2025). Previous studies have demonstrated that trophoblast lineage differentiation is accompanied by distinct mitochondrial adaptations. Cytotrophoblasts (CTBs) contain relatively large, ovoid mitochondria with organized lamellar cristae, whereas syncytiotrophoblasts (STBs) exhibit smaller, rounded mitochondria with less-defined or vesicular cristae (Acharya et al., 2026; De los Rios Castillo et al., 2011; Martinez et al., 1997). However, the structural and functional adaptations of mitochondria during extravillous trophoblast (EVT) development and their significance in EVT lineage differentiation remain poorly understood.

To characterize mitochondrial remodeling during EVT development, we examined mitochondrial ultrastructure and respiratory activity using the hTSC differentiation model (Okae et al., 2018). Although directed differentiation of hTSCs into EVTs typically requires 6–8 days to establish a mature EVT phenotype, we observed increased cell death between days 6 and 8. Therefore, to minimize the potential confounding effects of cell death on mitochondrial integrity and function, we restricted our analyses to day 6 of differentiation (Fig. 1A). Transmission electron microscopy revealed pronounced mitochondrial elongation and enhanced cristae formation and organization in differentiated EVTs compared with undifferentiated hTSCs (Fig. 1B, C). These ultrastructural adaptations were accompanied by increased mitochondrial oxygen flux and ATP production, indicating augmented mitochondrial oxidative phosphorylation and bioenergetic capacity during EVT development (Fig. 1D, E). Notably, despite these pronounced structural and functional adaptations, mitochondrial copy number did not differ significantly between hTSCs and EVTs (Fig. 1F), suggesting that the enhanced respiratory capacity during EVT differentiation is associated with mitochondrial remodeling rather than an increase in mitochondrial abundance. Importantly, pharmacological inhibition of mitochondrial ATP synthase with oligomycin significantly impaired EVT differentiation (Fig. 1G), providing functional evidence that mitochondrial respiratory activity is required for efficient acquisition of the differentiated EVT phenotype. Collectively, these findings reveal coordinated mitochondrial ultrastructural remodeling and enhancement of respiratory function during EVT differentiation and establish the functional importance of mitochondrial oxidative phosphorylation in human EVT development.

**Figure 1:**
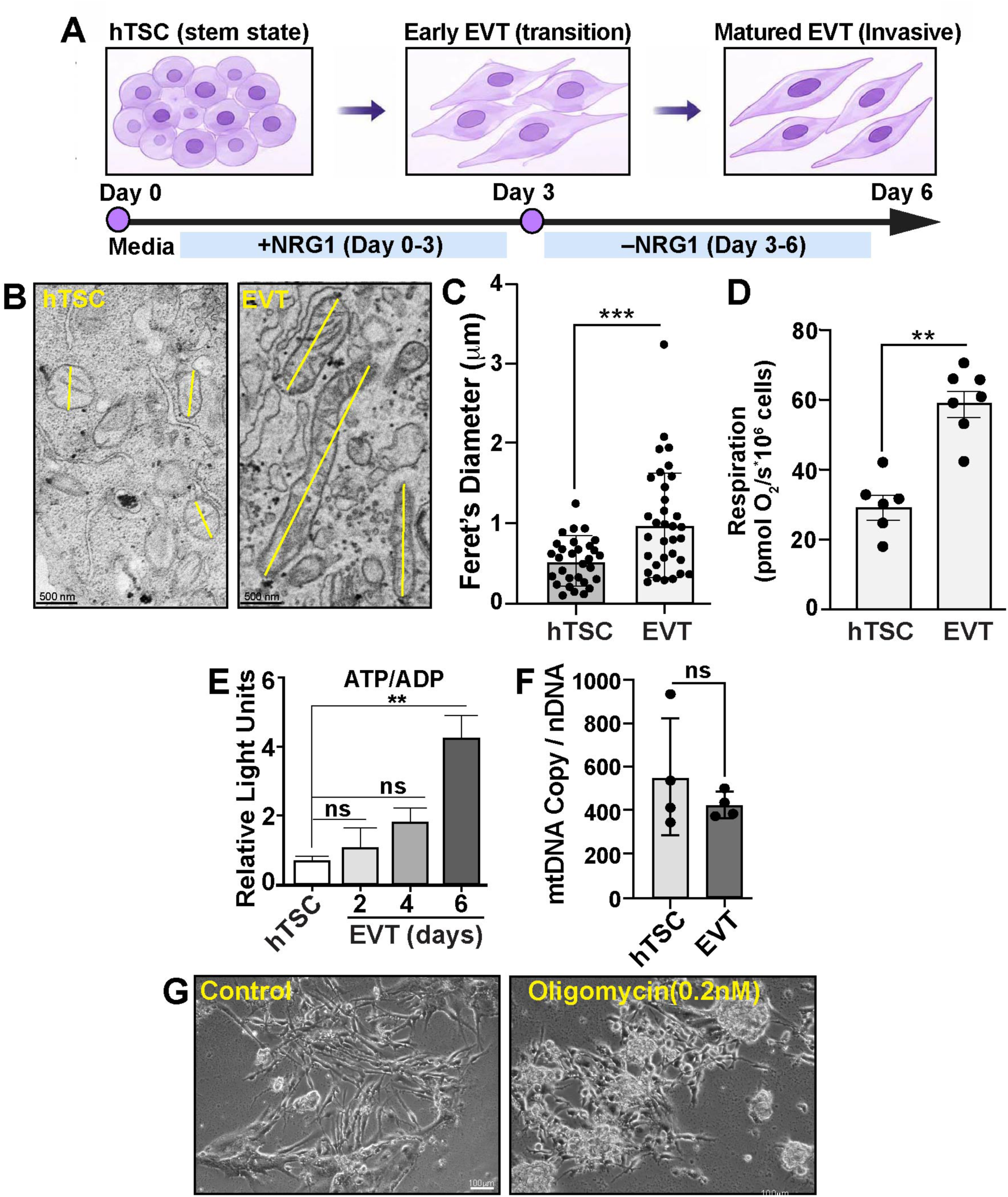
EVT development is associated with mitochondrial ultrastructural remodeling and enhanced respiratory function. (A) Schematic representation of the directed differentiation of human trophoblast stem cells (hTSCs) into extravillous trophoblasts (EVTs). (B) Representative transmission electron microscopy (TEM) images illustrating mitochondrial ultrastructural differences between undifferentiated hTSCs and differentiated EVTs. Yellow lines indicate the Feret diameters of individual mitochondria. Scale bar: 500 nm. (C) Quantification of mitochondrial Feret diameters from TEM images reveals a significant increase in mitochondrial size in EVTs compared with undifferentiated hTSCs (n = 30 mitochondria for hTSCs and n = 33 mitochondria for EVTs). (D) Quantification of mitochondrial-specific O₂ flux reveals significantly enhanced mitochondrial respiration in EVTs compared with undifferentiated hTSCs (n = 6 for hTSCs and n = 7 for EVTs; P ≤ 0.01). (E) Analysis of cellular ATP/ADP ratios reveals a significant increase in mature (day 6) EVTs (n = 3; P ≤ 0.001). (F) Quantification of mitochondrial DNA (mtDNA) copy numbers reveals no significant change during hTSC-to-EVT differentiation. (G) Representative micrographs of hTSCs cultured under EVT differentiation conditions for 6 days in the presence or absence of oligomycin, an inhibitor of mitochondrial ATP synthase. DMSO was used as the vehicle control.

### IFI27 Is Selectively Induced During Extravillous Trophoblast Differentiation

To identify molecular regulators that promote mitochondrial function during EVT development, we analyzed our previously reported scRNA-seq dataset from first-trimester human placentae (Ray et al., 2022; Saha et al., 2020). Trophoblast clusters representing undifferentiated CTBs, STB-committed CTBs, and EVT precursors were annotated based on the expression of *ELF5*, *ERVFRD-1*, and *MMP11*, respectively (Fig. 2A, B). Consistent with previously established trophoblast lineage signatures (Suryawanshi et al., 2018; Vento-Tormo et al., 2018), cluster 18 exhibited the highest expression of EVT-associated genes, including *MMP11*, indicative of a more advanced stage of EVT differentiation. Analysis of significantly upregulated genes in cluster 18 (p < 0.05; Dataset S1) identified several potential regulators of mitochondrial function (Fig. 2C). Notably, among these candidates, *IFI27* was prominently induced in EVT clusters (Fig. 2D) and was unique in its previously reported ability to localize to mitochondria and promote mitochondrial cristae formation. These observations prompted us to investigate whether IFI27 functions as a lineage-associated regulator that coordinates mitochondrial remodeling with human EVT development.

**Figure 2:**
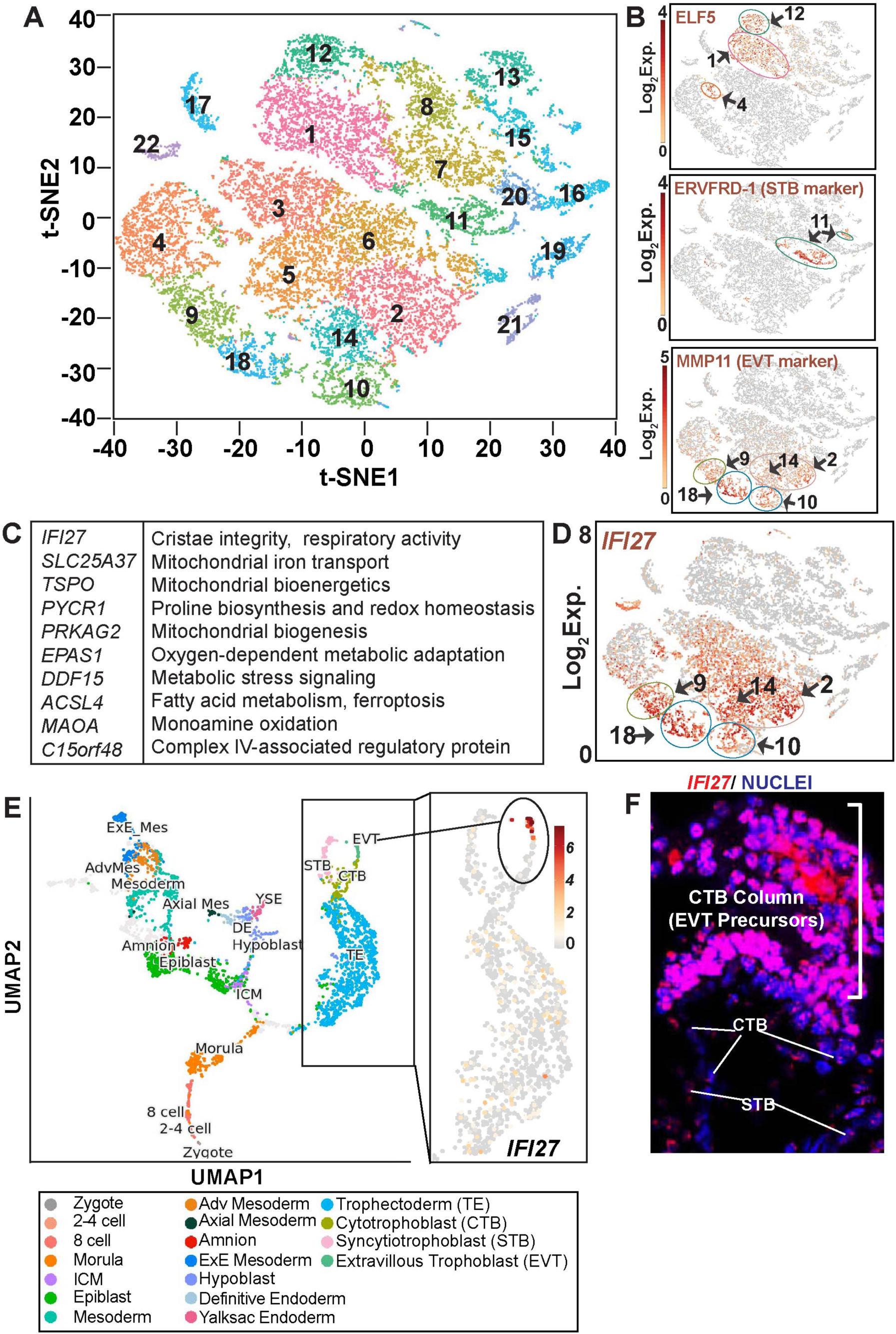
Selective induction of IFI27 during EVT development. (A) t-SNE plot of scRNA-seq data from first-trimester human placentae, identifying 22 distinct cell clusters. (B) Identification of undifferentiated CTBs, STB-committed CTBs, and EVT precursors based on the enriched expression of *ELF5, ERVFRD-1*, and *MMP11*, respectively. Notably, *MMP11* expression is highest in cluster 18, representing EVT precursors. (C) Expression profiles of mitochondrial regulators that are strongly upregulated in cluster 18. (D) t-SNE plot illustrating selective enrichment of *IFI27* expression in cell clusters representing EVT precursors. (E) Single-cell transcriptomic clustering of distinct cell populations during early human embryogenesis. The inset highlights selective *IFI27* expression within the EVT population. (F) Representative fluorescence in situ hybridization image showing robust *IFI27* expression in column CTBs (EVT precursors) of an anchoring villus from a 7-week human placenta.

To determine whether IFI27 induction is a distinctive feature of EVT development in the broader context of early human embryogenesis, we analyzed an integrated scRNA-seq dataset encompassing developmental stages from the zygote through gastrulation, including early extraembryonic lineage specification (Zhao et al., 2025). Comparative analysis across annotated embryonic and extraembryonic cell populations confirmed selective enrichment of IFI27 expression in the EVT lineage (Fig. 2E). To validate these transcriptomic observations in situ, we performed RNA fluorescence in situ hybridization (RNA-FISH) in first-trimester human placental tissues. These analyses revealed prominent *IFI27* expression in developing EVT precursors (Fig. 2F). Collectively, these complementary analyses establish selective IFI27 induction as a characteristic feature of EVT development and implicate IFI27 as a potential molecular regulator linking EVT lineage development with enhanced mitochondrial function.

### IFI27 Is Localized in Mitochondria in Extravillous Trophoblasts

The selective induction of IFI27 during EVT development prompted us to investigate its protein expression and subcellular localization using the hTSC differentiation model. Although previous studies reported increased IFI27 mRNA expression during hTSC-to-EVT differentiation (Kim et al., 2024; Moreno-Irusta et al., 2026), its protein abundance and intracellular distribution in EVTs remain unexplored. Consistent with published transcriptomic observations, our analyses revealed a marked increase in both IFI27 mRNA and protein levels during directed EVT differentiation (Fig. 3A, B). To determine its subcellular localization, we examined IFI27 distribution relative to mitochondrial transcription factor A (TFAM), a mitochondrial nucleoid-associated protein essential for mitochondrial DNA maintenance and transcription (Kukat et al., 2015; Larsson et al., 1998). Immunofluorescence analysis revealed prominent co-localization of IFI27 with TFAM-positive mitochondrial structures in differentiated EVTs (Fig. 3C). These findings establish the mitochondrial association of IFI27 in human EVTs and support its potential role in regulating mitochondrial structural and functional remodeling during EVT development.

**Figure 3:**
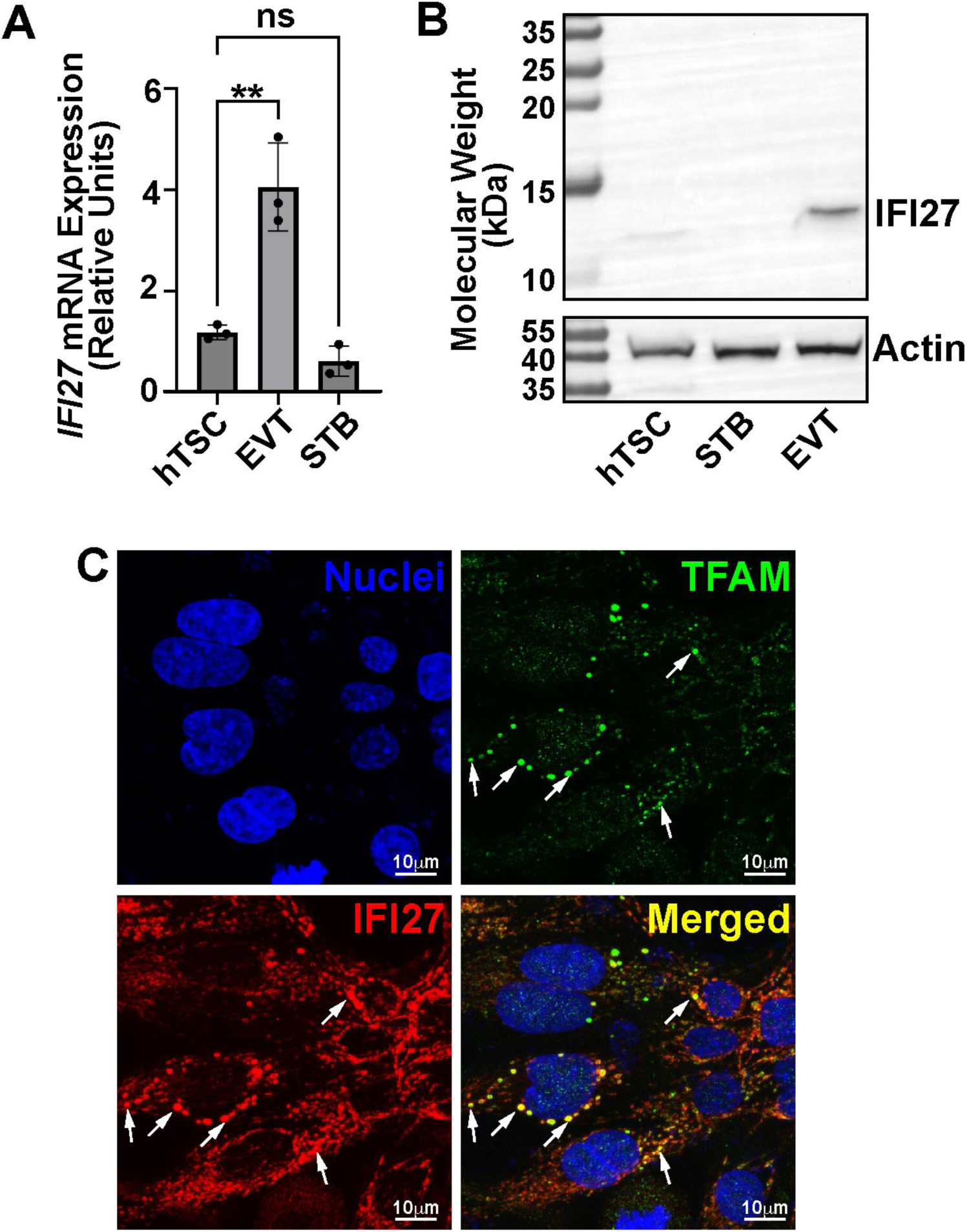
IFI27 Is Localized to Mitochondria in EVTs. (A) Quantitative RT-PCR analysis showing relative IFI27 mRNA expression in three human trophoblast cell types: human trophoblast stem cells (hTSCs), syncytiotrophoblasts (STBs), and extravillous trophoblasts (EVTs) (n = 3; P ≤ 0.001). (B) Representative Western blot showing selective induction of IFI27 protein during hTSC differentiation into EVTs. (C) Representative immunofluorescence images demonstrating co-localization of IFI27 with the mitochondrial marker TFAM in EVTs. White arrows indicate mitochondria exhibiting co-localization of IFI27 and TFAM.

### IFI27 Is Essential for Terminal Maturation of Extravillous Trophoblasts

To investigate the functional requirement of IFI27 in trophoblast lineage development, we employed an RNA interference (RNAi)-mediated loss-of-function approach to deplete IFI27 expression in hTSCs (Fig. 4A, B). Control and IFI27_Low_hTSCs were subsequently assessed for their capacity to self-renew under stem-state culture conditions and their ability to undergo directed differentiation into STB and EVT lineages. Under stem state culture conditions, IFI27_Low_hTSCs exhibited comparable proliferation and characteristic colony morphology to control cells (Fig. 4C). Similarly, IFI27 depletion did not appreciably affect STB differentiation (Fig. 4D). Consistent with these observations, quantitative RT-PCR analyses revealed no significant alterations in the mRNA expression of the stem-state marker *TEAD4* or the STB-associated marker *ERVFRD-1* under their respective culture conditions (Fig. 4E). Collectively, these findings indicate that IFI27 is dispensable for hTSC maintenance and STB lineage differentiation.

**Figure 4:**
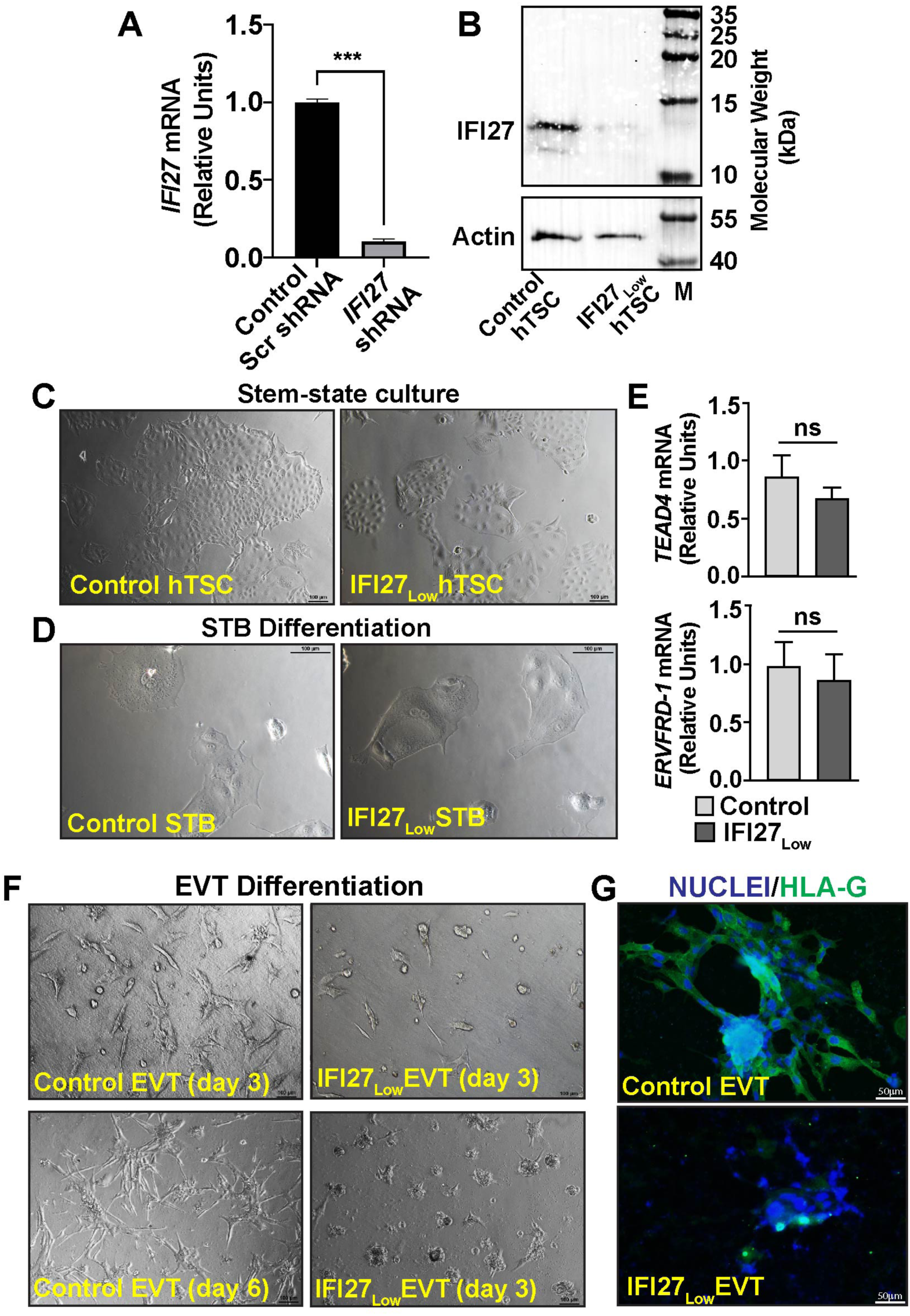
IFI27 is Essential for EVT Maturation. (A) Quantitative RT-PCR analysis confirming efficient depletion of *IFI27* mRNA in hTSCs following shRNA-mediated knockdown (n = 3; P ≤ 0.0001). (B) Representative Western blot showing IFI27 protein expression following EVT differentiation of control and IFI27_Low_hTSCs. (C) Representative micrographs showing the morphology of control and IFI27_Low_hTSCs maintained under stem-state culture conditions. (D) Representative micrographs showing STB differentiation of control and IFI27_Low_hTSCs. (E) Quantitative RT-PCR analyses showing the expression of the hTSC stem-state marker *TEAD4* and the STB marker *ERVFRD-1* in control and IFI27_Low_hTSCs under their respective culture conditions (n = 3). (F) Representative micrographs illustrating morphological changes in control and IFI27_Low_hTSCs at days 3 and 6 of directed EVT differentiation. (G) Representative immunofluorescence images demonstrating reduced expression of the EVT marker HLA-G in EVTs derived from IFI27_Low_hTSCs.

Interestingly, IFI27 depletion did not substantially affect the early stages of EVT differentiation, as both control and IFI27_Low_hTSCs underwent comparable initial morphological changes associated with EVT lineage commitment. However, a pronounced developmental defect emerged during the later stages of differentiation. Whereas control cells progressively acquired the characteristic morphology of mature EVTs, IFI27_Low_hTSCs failed to complete this transition (Fig. 4F). Consistent with these morphological observations, induction of the EVT-associated protein HLA-G was significantly impaired in IFI27-depleted cells (Fig. 4G). These findings indicate that IFI27 is not required for the initiation of EVT differentiation but is critical for subsequent developmental progression toward the terminally differentiated phenotype.

To gain mechanistic insight into the impaired EVT development associated with IFI27 depletion, we performed global transcriptomic analyses of control and IFI27-depleted hTSCs at day 2 of directed EVT differentiation. This early time point was selected to capture transcriptional perturbations preceding overt phenotypic abnormalities. Using a 1.5-fold change in expression as the cutoff, RNA-seq analyses identified 745 downregulated and 834 upregulated genes in IFI27-depleted cells (Fig. 5A, Dataset S2). Notably, several EVT-associated genes, including NOTUM and MMP11, were downregulated, whereas STB-associated genes, such as KISS1 and PSG1, exhibited increased expression (Fig. 5B). Interestingly, other EVT-associated genes, including PLAC8 and MMP2, were also upregulated (Dataset S2). Thus, rather than uniformly suppressing the EVT-specific transcriptional program, IFI27 depletion disrupted the coordinated expression of trophoblast lineage-associated genes, suggesting an aberrant differentiation trajectory. Although these transcriptomic alterations did not reveal a definitive molecular mechanism underlying the developmental defect, our loss-of-function studies identify IFI27 as a previously unrecognized regulator of human EVT development, with a selective requirement for the progression of differentiating trophoblasts toward the mature EVT phenotype.

**Figure 5:**
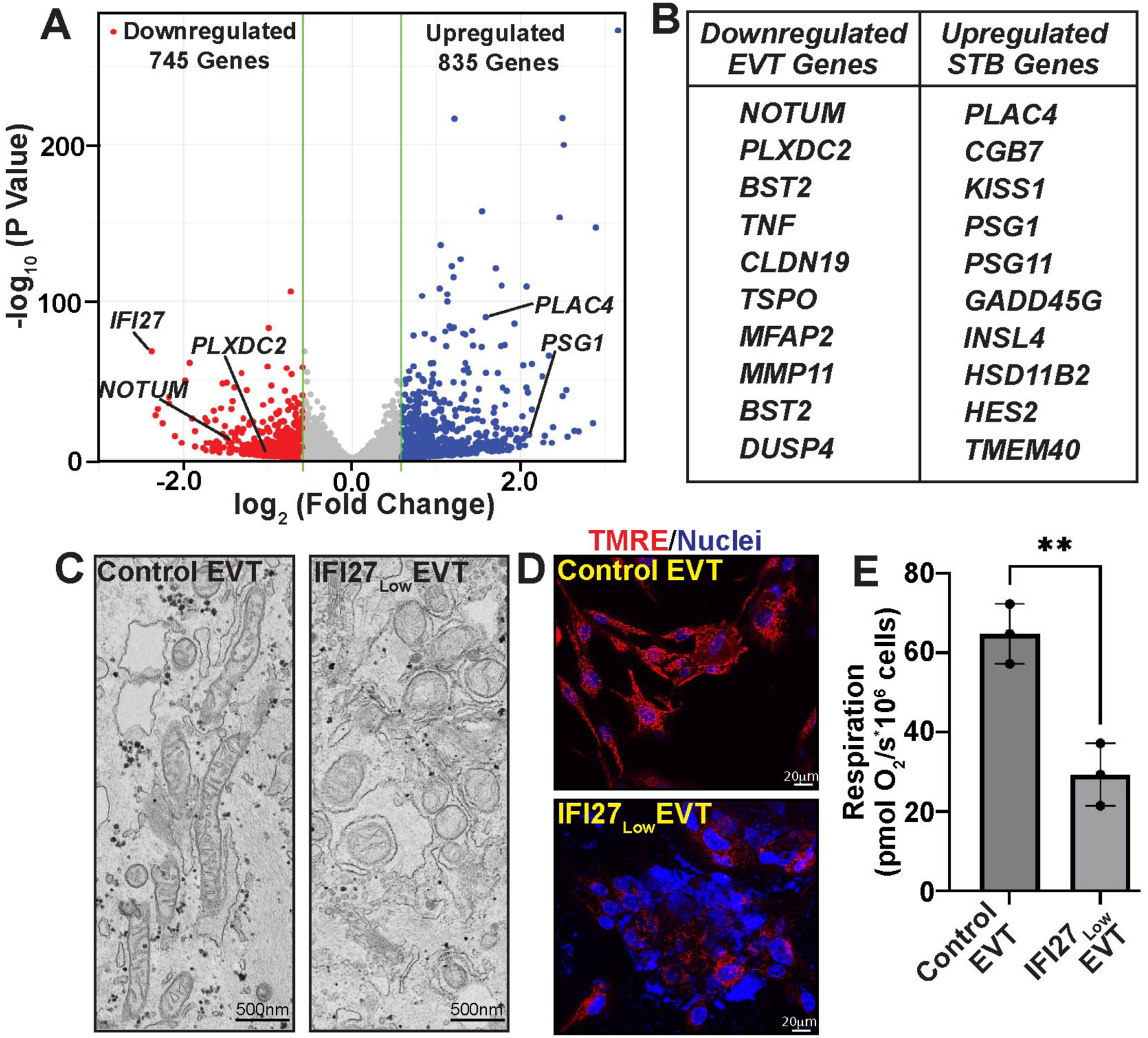
IFI27 Regulates Mitochondrial Structure and Function During EVT Development. (A) Volcano plot showing differentially expressed genes in IFI27_Low_hTSCs undergoing EVT differentiation. Downregulation of *IFI27* and EVT-specific genes (*NOTUM* and *PLXDC2*), along with upregulation of STB-specific genes (*PSG1* and *PLAC4*), is highlighted. (B) List of EVT-specific and STB-specific genes that are markedly downregulated and upregulated, respectively, upon EVT differentiation of IFI27_Low_hTSCs. (C) Representative transmission TEM images illustrating mitochondrial ultrastructural alterations in EVTs derived from IFI27_Low_hTSCs compared with those derived from control hTSCs. Scale bar: 500 nm. (D) Assessment of mitochondrial membrane potential using the fluorescent dye tetramethylrhodamine ethyl ester (TMRE), demonstrating reduced mitochondrial membrane potential in EVTs derived from IFI27_Low_hTSCs. (E) Quantification of mitochondrial-specific O₂ flux revealing significantly impaired mitochondrial respiration in EVTs derived from IFI27_Low_hTSCs compared with those derived from control hTSCs. Data from three independent experiments are shown (P ≤ 0.01).

### IFI27 Is Required for Mitochondrial Structural Maturation During EVT Differentiation

As we established a functional requirement for IFI27 during EVT development, we next investigated the cellular mechanisms underlying its activity. Previous studies have identified IFI27 as a mitochondria-associated interferon-stimulated protein capable of modulating mitochondrial membrane potential, apoptotic signaling, and cellular survival (Cui et al., 2023; Jin et al., 2018; Rosebeck and Leaman, 2008). As EVT differentiation is accompanied by mitochondrial elongation, increased cristae organization, and enhanced mitochondrial respiration (Fig. 2), we investigated whether IFI27 localizes to mitochondria in EVTs and whether actively contributes to the mitochondrial remodeling associated with EVT maturation.

To directly investigate whether IFI27 is required for mitochondrial structural remodeling during EVT differentiation, we examined mitochondrial ultrastructure in control and IFI27_Low_hTSCs undergoing directed EVT differentiation using transmission electron microscopy. In contrast to control EVTs, which exhibited elongated mitochondria with well-organized cristae, EVTs derived from IFI27_Low_hTSCs displayed pronounced ultrastructural abnormalities, characterized by an accumulation of mitochondria with poorly developed and disorganized cristae (Fig. 5C). To determine whether these structural abnormalities were associated with impaired mitochondrial function, we assessed mitochondrial membrane potential (ΔΨm) using the membrane potential-sensitive fluorescent dye, TMRE. Notably, IFI27 depletion resulted in markedly reduced TMRE fluorescence upon EVT differentiation, indicative of mitochondrial membrane depolarization (Fig. 5D). Consistent with these findings, high-resolution respirometry using the Oroboros system revealed significantly reduced mitochondrial respiration in EVTs derived from IFI27_Low_hTSCs compared with control EVTs (Fig. 5E). Collectively, these findings demonstrate that IFI27 depletion compromises both mitochondrial ultrastructural remodeling and respiratory function normally associated with EVT differentiation. The persistence of disorganized cristae, together with mitochondrial membrane depolarization and impaired respiration, suggests that IFI27 plays a critical role in coordinating mitochondrial structural and functional maturation during EVT development.

## Discussion

In this study, we identify IFI27 as a previously unrecognized regulator of mitochondrial maturation during human EVT development. We demonstrate that IFI27 is selectively induced during EVT differentiation, is enriched in developing EVTs in first-trimester human placenta, and is required for efficient EVT maturation. Furthermore, IFI27 localizes to mitochondria, and its depletion disrupts mitochondrial cristae organization. Importantly, these findings establish a functional connection between IFI27 expression, mitochondrial organization, and EVT development during human placentation (Fig. 6). Our findings also raise the possibility that disruption of IFI27-dependent mitochondrial maturation may contribute to defective trophoblast differentiation during early human placentation.

**Figure 6:**
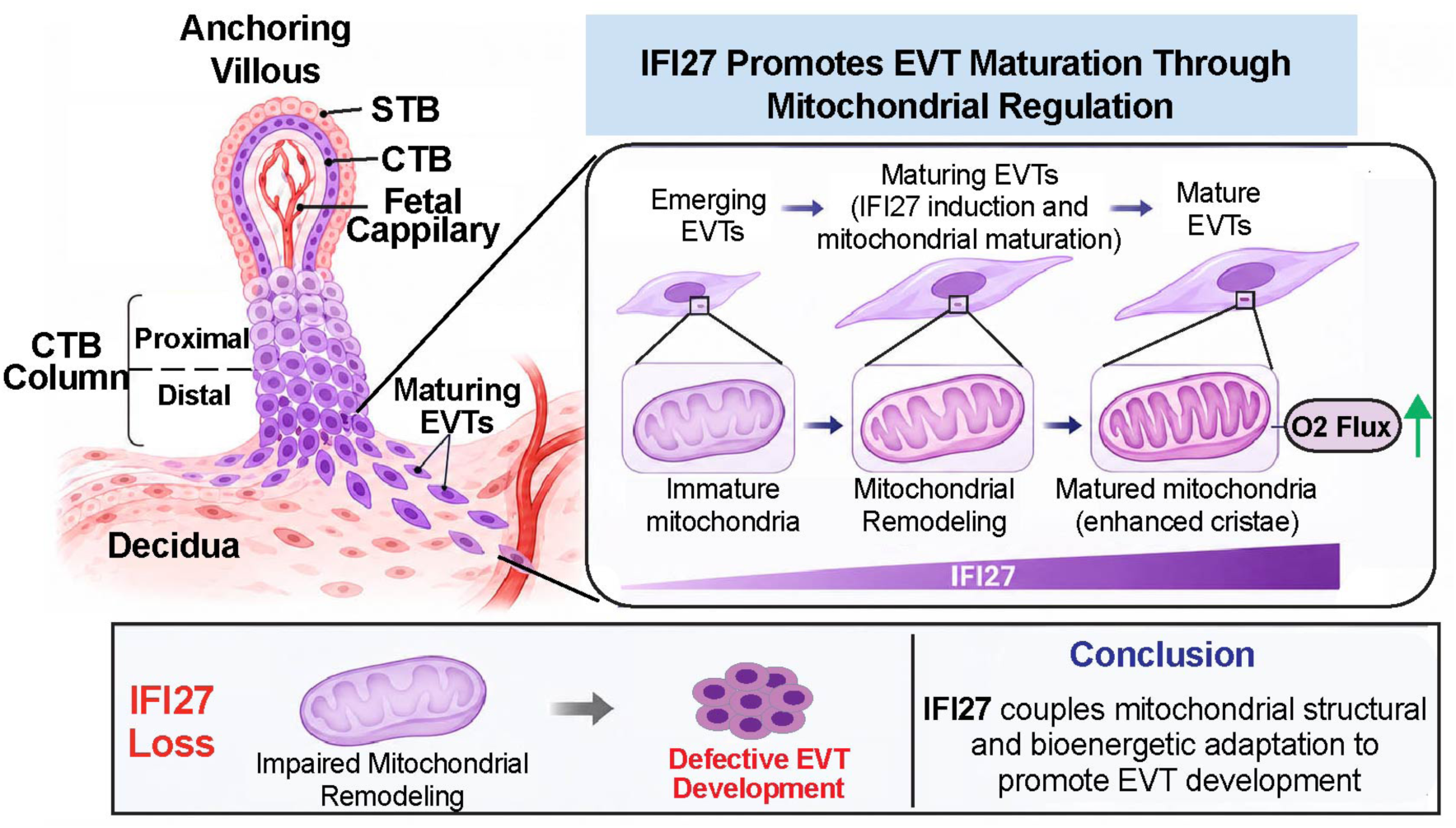
IFI27 drives human extravillous trophoblast development through mitochondrial maturation. During early human placentation, CTB progenitors within the anchoring villi differentiate into EVTs, which invade the maternal decidua and remodel uterine spiral arteries. EVT differentiation is accompanied by selective induction of IFI27, which localizes to mitochondria and promotes mitochondrial structural and functional maturation, characterized by mitochondrial elongation, enhanced cristae formation and organization, and increased mitochondrial respiration. Depletion of IFI27 compromises mitochondrial ultrastructural remodeling and respiratory activity, resulting in defective terminal EVT differentiation. These findings identify IFI27 as a previously unrecognized developmental regulator that couples mitochondrial structural and bioenergetic adaptation with EVT lineage progression, potentially supporting trophoblast invasion and spiral artery remodeling during early human placentation.

Mitochondria are increasingly recognized as active regulators of cellular differentiation through their roles in energy metabolism, redox homeostasis, and intracellular signaling (Bahat and Gross, 2019; Chandel, 2014). Previous studies have demonstrated that CTBs and syncytiotrophoblasts STBs exhibit distinct mitochondrial morphologies and metabolic characteristics (Acharya et al., 2026; De los Rios Castillo et al., 2011; Martinez et al., 1997), reflecting their specialized physiological functions. However, mitochondrial remodeling during EVT differentiation has remained poorly characterized. Our findings demonstrate that hTSC-to-EVT differentiation is accompanied by mitochondrial elongation, increased cristae organization, and enhanced oxygen consumption. Importantly, pharmacological inhibition of mitochondrial ATP synthase with oligomycin impaired EVT maturation, indicating that oxidative phosphorylation contributes to normal EVT development. These observations suggest that mitochondrial structural and bioenergetic maturation are integral components of the EVT differentiation program. Given the substantial metabolic demands associated with cellular migration, extracellular matrix remodeling, and acquisition of invasive properties (Cunniff et al., 2016; Garde et al., 2022), mitochondrial maturation may be particularly important for supporting specialized EVT functions. Nevertheless, whether these mitochondrial adaptations directly regulate EVT lineage-specific transcriptional programs or primarily support the metabolic requirements of differentiated cells remains to be determined.

A major finding of our study is the identification of IFI27 as a critical regulator of EVT differentiation. Our integrated single-cell transcriptomic analyses, together with RNA-FISH in first-trimester placental tissues, demonstrate preferential IFI27 expression in developing EVTs. Furthermore, IFI27 protein is induced during hTSC-to-EVT differentiation, and its depletion markedly impairs EVT maturation. These findings establish that IFI27 is not simply a lineage-associated marker but contributes functionally to EVT development. Importantly, they suggest that proteins conventionally associated with innate immune responses may perform specialized developmental functions in human trophoblasts.

In EVTs IFI27 co-localizes with TFAM in mitochondria. TFAM is essential for mitochondrial DNA maintenance and transcription, raising the possibility that IFI27 functions in proximity to mitochondrial regulatory machinery. Notably, IFI27 depletion resulted in an accumulation of mitochondria with poorly developed cristae, contrasting with the elongated mitochondria containing well-organized cristae observed during normal EVT differentiation. Because mitochondrial cristae architecture is closely associated with respiratory chain supercomplexes assembly and oxidative phosphorylation efficiency (Cogliati et al., 2013), these ultrastructural abnormalities may compromise mitochondrial bioenergetic maturation and contribute to defective EVT development during pathological pregnancies. However, whether IFI27 directly regulates cristae-associated proteins, mitochondrial DNA transcription, or respiratory complex assembly remains unknown.

An intriguing question arising from our findings concerns the developmental signals responsible for selective IFI27 induction in EVTs. Human trophoblasts exhibit constitutive expression of interferon-stimulated genes even in the absence of infection (Bayer et al., 2016), suggesting that innate immune-associated pathways may contribute to normal placental development. Human endogenous retroviruses (HERVs), which are transcriptionally active during trophoblast development (Chuong et al., 2013; Mi et al., 2000), represent potential sources of endogenous immunostimulatory RNA. Importantly, recent studies demonstrated that endogenous repetitive-element-derived RNAs, including Alu-containing transcripts associated with the placenta-specific C19MC locus, can activate RIG-I-like receptor signaling and promote constitutive type III interferon expression in trophoblasts (Wickramage et al., 2023). Studies of viral mimicry in other cellular contexts (Chiappinelli et al., 2015; Roulois et al., 2015) further support the plausibility of endogenous RNA sensing. These observations raise the possibility that developmentally regulated HERV transcription generates RNA species capable of activating RIG-I (DDX58) and/or MDA5 (IFIH1), leading to mitochondrial antiviral-signaling protein (MAVS)-dependent interferon signaling and subsequent IFI27 induction. Such a mechanism could establish a regulatory connection between endogenous retroviral activity, innate immune signaling, and mitochondrial maturation during EVT development. Interestingly, RIG-I and MDA5 mediate RNA sensing (Kato et al., 2006), and MAVS resides on the mitochondrial outer membrane (Seth et al., 2005), providing a potential signaling interface between endogenous RNA sensing and mitochondrial regulation. However, the involvement of HERV-derived RNAs or RIG-I/MDA5–MAVS signaling in IFI27 induction remains hypothetical. Future studies examining candidate HERV transcripts and genetically disrupting DDX58, IFIH1, or MAVS will be necessary to establish whether this pathway regulates IFI27 expression during EVT differentiation.

Our findings may also have implications for understanding placental dysfunction. Defective EVT differentiation and inadequate spiral artery remodeling are associated with preeclampsia and fetal growth restriction; conditions frequently accompanied by mitochondrial dysfunction, oxidative stress, and altered respiratory activity (Bina et al., 2022; Brosens et al., 2011; Burton and Jauniaux, 2018; Burton et al., 2019; Holland et al., 2018; Mando et al., 2014; Voros et al., 2025). Although mitochondrial abnormalities in these disorders have largely been investigated as consequences of placental stress, our findings suggest that defective mitochondrial maturation may also compromise trophoblast development at earlier stages of placentation. In this context, inadequate IFI27 activity could potentially impair mitochondrial organization and EVT maturation, contributing to abnormal placental development. However, direct evidence linking IFI27 dysregulation to human pregnancy complications is currently lacking, and studies using clinical placental specimens will be necessary to establish its pathological relevance.

In summary, our study identifies IFI27 as a previously unrecognized regulator of mitochondrial structural maturation and EVT differentiation during human placentation. The selective induction of IFI27 during EVT development, its mitochondrial association, and the disruption of mitochondrial cristae organization following IFI27 depletion support a functional role for this interferon-stimulated protein in trophoblast development. We further propose that endogenous retroviral RNA sensing through RIG-I/MDA5–MAVS signaling may represent an upstream mechanism contributing to IFI27 induction, although this possibility requires experimental validation. Collectively, our findings uncover a previously unappreciated connection between an innate immune-associated protein, mitochondrial maturation, and human EVT development, providing a foundation for investigating how mitochondrial regulatory pathways contribute to normal placentation and pregnancy complications.

## Author Contributions

Soumen Paul conceived the project, designed experiments and wrote the manuscript. Purbasa Dasgupta designed and performed experiments and wrote part of the manuscript. Rajnish Kumar performed all data processing and downstream bioinformatics analyses. Soma Ray, Asef Jawad Niloy performed experiments, analyzed data. Danilel Jalilpoor processed human placental tissues.

## Acknowledgement

This research was supported by NIH grants HD113673, HD103161, HD062546, HD101319 and HD119510 to S.P. This study was also supported by various core facilities, including the Genomics Core, Flowcytometry core, Imaging and Histology Core and Metabolism Core facility of the University of Kansas Medical Center. We acknowledge supports from Dr. Namrata Roy, Brooke Mitrisin and Dr. Mounika Vallakati for general experimental supports. We acknowledge the support of Dr. Heather Wilkins for the Orboros Respirometry Assay. We also acknowledge administrative support from the Department of Pathology Internal Medicine and the Institute for Reproduction and Developmental Sciences of the University of Kansas Medical Center.

## Notes

### Competing Interest Statement

The authors have declared no competing interest.

